# Metabolic rate in relation to nest architecture and body mass in passerine birds: an exploratory analysis

**DOI:** 10.64898/2026.12.05.771590

**Authors:** Kiara L L’Herpiniere, Marie E Herberstein

**Affiliations:** School of Natural Sciences, Macquarie University, Sydney, New South Wales 2109, Australia; Leibniz Institute for the Analysis of Biodiversity Change, Bonn, Germany; Department of Biology, University of Hamburg, Hamburg, Germany

**Keywords:** metabolic rate, body mass, nest architecture, allometry, phylogenetic comparative methods, passerines

## Abstract

Nest architecture is thought to influence thermal conditions during incubation and may therefore affect the metabolic demands of birds. We explored the relationship between nest type and metabolic rates in a subset of passerines for which data was available, using phylogenetically controlled comparative analyses. Initial analyses suggested differences in metabolic scaling among nest types; however, these effects disappeared when comparisons were restricted to species within a shared body mass range. Metabolic rate scaled strongly with body mass, and revealed a high phylogenetic signal but was not associated with nest type. Heterogeneity in metabolic rate measurements and the absence of seasonal and climatic controls limit the interpretation of these findings. Nevertheless, this exploratory analysis highlights the importance of accounting for body size and phylogeny when testing ecological hypotheses using comparative data, and provides a basis for future investigation of the relationship between nest architecture and avian energetics.

## Introduction

Nest architecture is widely thought to influence the thermal environment experienced by avian eggs and incubating adults. Enclosed nests, such as domed nests and cavities, reduce convective heat loss and provide more stable microclimates than open nests (1–3). These differences may influence the energetic demands placed on both incubating adults and developing embryos.

If nest structure buffers thermal conditions, species using more enclosed nests may experience reduced energetic costs associated with thermoregulation and incubation. Conversely, species nesting in exposed environments may face greater thermal challenges, potentially leading to increased energetic demands or compensatory physiological traits. This would predict that metabolic rates differ systematically among nest types. However, metabolic rate is strongly influenced by body size and phylogenetic history (4), which may confound comparisons among species. In particular, differences in body size distribution among nest types could generate apparent differences in metabolic rate that are not directly attributed to nest structure.

Here, we use publicly available data to test whether metabolic rates differ among nest-types in passerine birds. Passerines represent a diverse radiation encompassing a wide range of nesting strategies, spanning a gradient of environmental exposure from open nests to enclosed domed nests and cavities. We test whether nest type explains variation in metabolic rate beyond body size and phylogeny.

## Methods

### Nest types

*Nest types* were assembled from Medina *et al*., (2022) (5), who compiled species-level nest information from Birds of the World (BW) (6). Nest types were categorised as: open (cup or a platform nest; *n =* 43), domed (nests with a roof or side entrance; *n =* 30) and cavity nests (*n =* 12).

### Metabolic rate & body mass

*Metabolic rates* (hereafter MR), expressed in watts (W), were extracted from an animal trait database (7), available from https://animaltraits.org/. The dataset included basal (n = 61), standard (n = 20), field (n = 3), and unspecified (n = 1) metabolic rate measurements. These measurements were pooled for the present exploratory analysis, without accounting for differences in measurement protocols.

*Body mass* was also taken from the animal traits database, reported as the average body mass in kilograms (Kg), to control for body mass (as per (8)). The final dataset comprised 85 passerine species with complete metabolic rate and body mass data.

### Statistical Analyses & Phylogenetic framework

All analyses were conducted in R (v4.5.2) (9) using the packages *dplyr and ggplot2* for data manipulation, organisation and visualisation (10,11). To test whether MR differed among nest types while accounting for body mass and shared evolutionary history, we fitted phylogenetic generalised least squares regression (PGLS) models using the *caper* package (12). Phylogenetic signal (λ) was estimated by maximum likelihood. We used a maximum clade credibility tree (MCC) tree derived from 1000 phylogenies sampled from birdtree.org (13), generated using the *phangorn* package (14). Phylogenetic analyses and tree manipulation were conducted using the R package *ape* and *picante(15,16)*. MR and body mass were log-transformed for the analysis. In the statistical tests using the MCC tree, we report the estimates and p-values calculated, and tests were interpreted with respect to their strength of evidence rather than significance, as recommended by (17).

### We fitted three models

*Model 1:* We included MR as the response variable (log transformed), nest type (with levels open/domed/cavity) and body mass (log transformed) as predictors. To account for the positive association between MR & body mass, we included an interaction between these variables.

*Model 2:* To exclude the possibility that the slopes and intercepts of MR are being driven by the differences in size ranges (i.e., all of the smallest birds are dome nesters and all of the largest birds are cup nesters) we ran a complementary analysis looking at a reduced dataset of bird species in the overlapping mass range [0.05-0.008 Kg] (Subset sample sizes: Open nests n=36, Domed nests n=19 and Cavities n=8).

*Model 3:* To evaluate whether the intercepts differ between nest types, we ran a final model on this subset without the interaction and report the ΔAIC between the models. This approach gives us the greatest power to assess differences in mass-corrected metabolic rate between nest types.

## Results

MR scaled positively with body mass across all models, with a strong phylogenetic signal (*Model 1*: estimate = 0.73 ± 0.05 SE, *p* < 0.001, λ ≈ 0.94). In the full dataset (*Model 1*), the interaction between body mass and nest type was significant (F_5,79_ = 58.64, *p* < 0.001, R^2^ = 0.79, Table 1a), suggesting that scaling relationships differed among nest types.

**Table 1:**
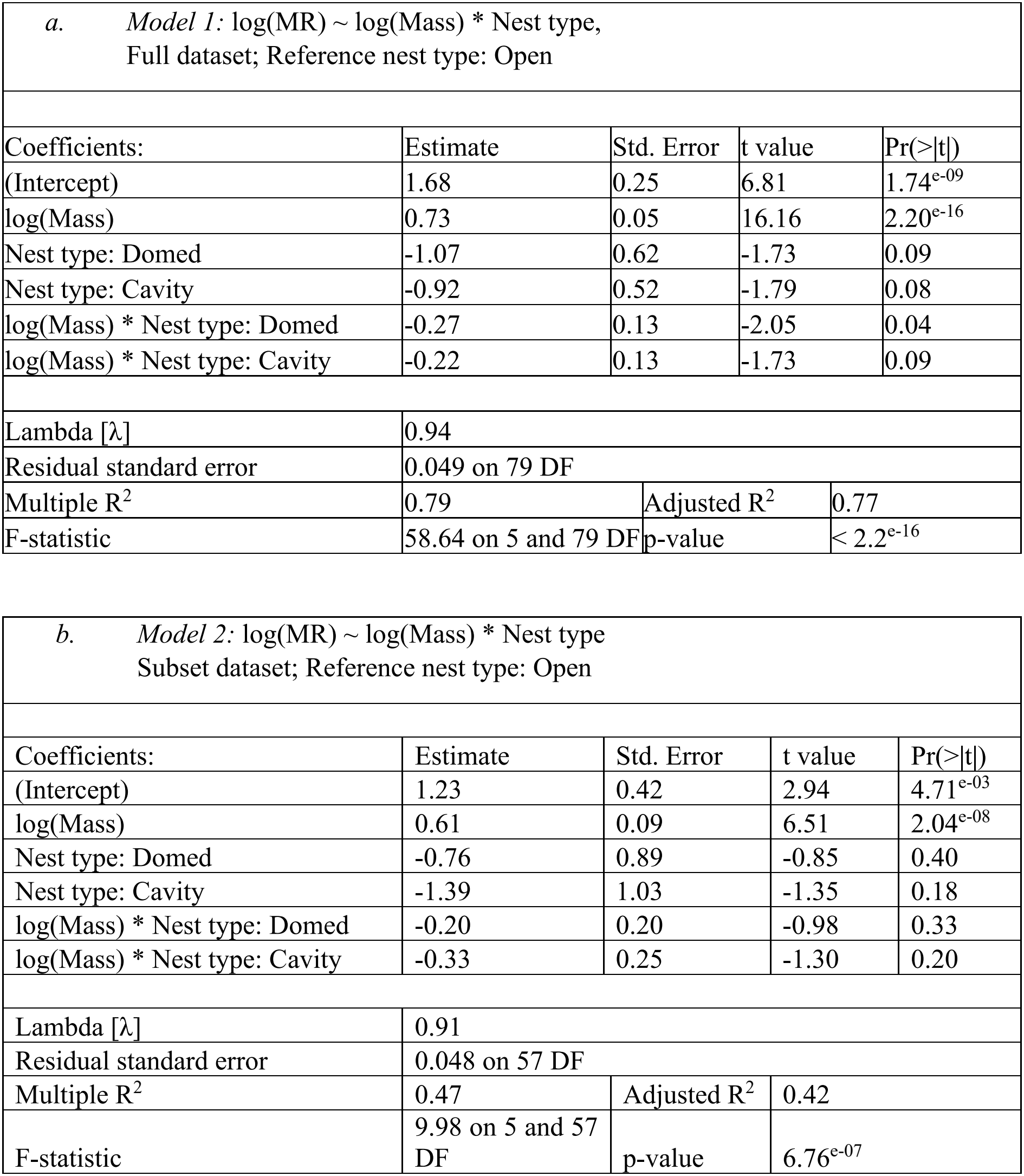
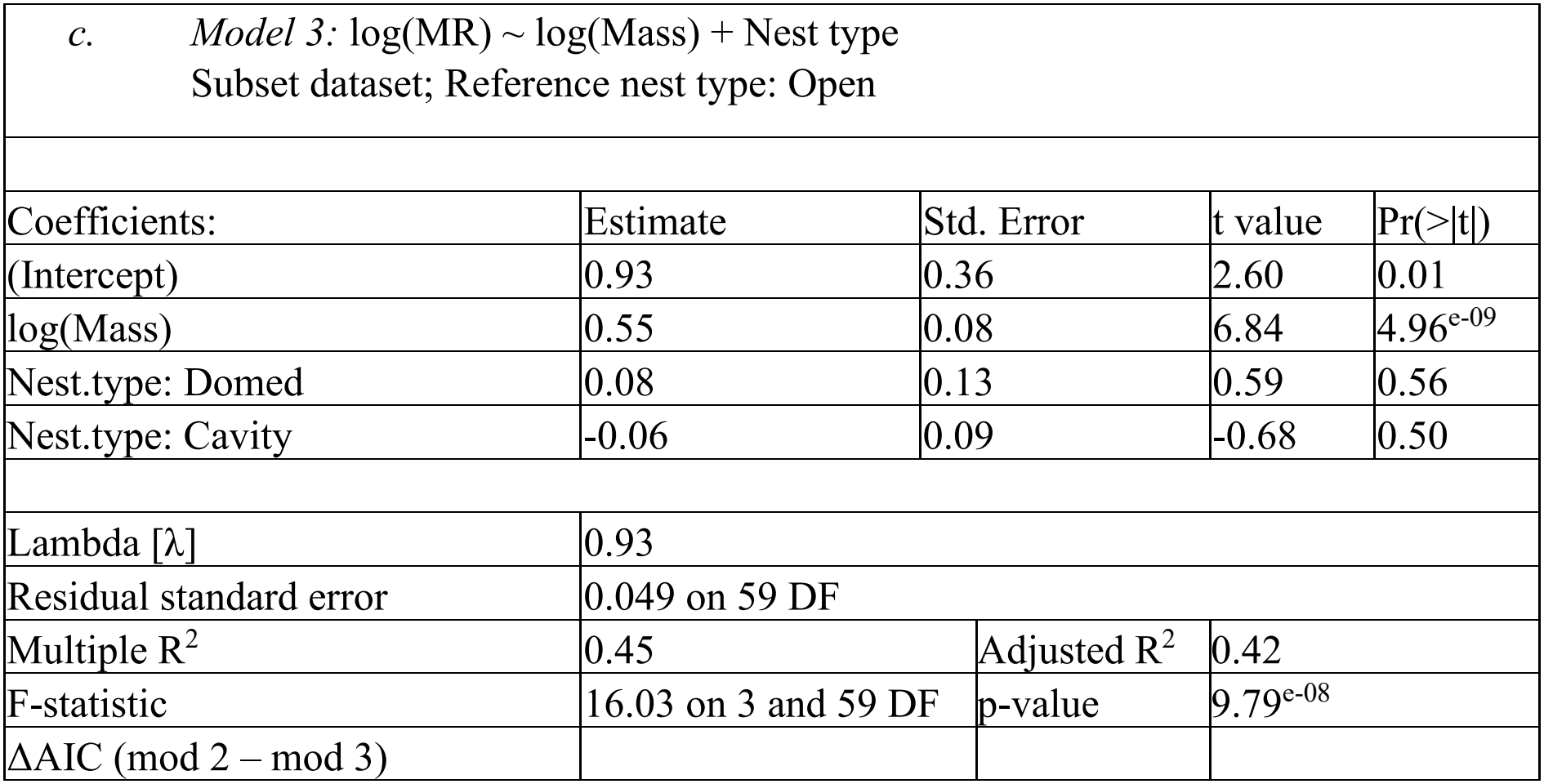
Results of the PGLS models testing the association between (log) metabolic rates (MR), (log) body mass, and nest types (open nests (n=43), domes (n=30) and cavities (n=12) in 85 species of songbirds. Estimates, t-value and p-value from model with MCC tree as phylogenetic control.

| *a.* *Model 1:* log(MR) ~ log(Mass) \* Nest type,<br>Full dataset; Reference nest type: Open |  |  |  |  |
| Coefficients: | Estimate | Std. Error | t value | Pr(>\|t\|) |
|---|---|---|---|---|
| (Intercept) | 1.68 | 0.25 | 6.81 | 1.74<sup>e-09</sup> |
| log(Mass) | 0.73 | 0.05 | 16.16 | 2.20<sup>e-16</sup> |
| Nest type: Domed | -1.07 | 0.62 | -1.73 | 0.09 |
| Nest type: Cavity | -0.92 | 0.52 | -1.79 | 0.08 |
| log(Mass) * Nest type: Domed | -0.27 | 0.13 | -2.05 | 0.04 |
| log(Mass) * Nest type: Cavity | -0.22 | 0.13 | -1.73 | 0.09 |
| Lambda [λ] | 0.94 |  |  |  |
| Residual standard error | 0.049 on 79 DF |  |  |  |
| Multiple R<sup>2</sup> | 0.79 | Adjusted R<sup>2</sup> | 0.77 |  |
| F-statistic | 58.64 on 5 and 79 DF | p-value | < 2.2<sup>e-16</sup> |  |
| *b.* *Model 2:* log(MR) ~ log(Mass) \* Nest type<br>Subset dataset; Reference nest type: Open |  |  |  |  |
| Coefficients: | Estimate | Std. Error | t value | Pr(>\|t\|) |
| (Intercept) | 1.23 | 0.42 | 2.94 | 4.71<sup>e-03</sup> |
| log(Mass) | 0.61 | 0.09 | 6.51 | 2.04<sup>e-08</sup> |
| Nest type: Domed | -0.76 | 0.89 | -0.85 | 0.40 |
| Nest type: Cavity | -1.39 | 1.03 | -1.35 | 0.18 |
| log(Mass) * Nest type: Domed | -0.20 | 0.20 | -0.98 | 0.33 |
| log(Mass) * Nest type: Cavity | -0.33 | 0.25 | -1.30 | 0.20 |
| Lambda [λ] | 0.91 |  |  |  |
| Residual standard error | 0.048 on 57 DF |  |  |  |
| Multiple R<sup>2</sup> | 0.47 | Adjusted R<sup>2</sup> | 0.42 |  |
| F-statistic | 9.98 on 5 and 57 DF | p-value | 6.76<sup>e-07</sup> |  |
| *c.* *Model 3:* log(MR) ~ log(Mass) + Nest type<br>Subset dataset; Reference nest type: Open |  |  |  |  |
| Coefficients: | Estimate | Std. Error | t value | Pr(>\|t\|) |
| (Intercept) | 0.93 | 0.36 | 2.60 | 0.01 |
| log(Mass) | 0.55 | 0.08 | 6.84 | 4.96<sup>e-09</sup> |
| Nest.type: Domed | 0.08 | 0.13 | 0.59 | 0.56 |
| Nest.type: Cavity | -0.06 | 0.09 | -0.68 | 0.50 |
| Lambda [λ] | 0.93 |  |  |  |
| Residual standard error | 0.049 on 59 DF |  |  |  |
| Multiple R<sup>2</sup> | 0.45 | Adjusted R<sup>2</sup> | 0.42 |  |
| F-statistic | 16.03 on 3 and 59 DF | p-value | 9.79<sup>e-08</sup> |  |
| ΔAIC (mod 2 – mod 3) |  |  |  |  |

However, when analyses were restricted to species within the shared body mass range (*Model 2*), the interaction between MR and nest type was no longer supported, and nest type showed no detectable effect on either the slope or the intercept of the relationship between metabolic rate and body mass (Table 1b). Consistent with this, removal of the interaction term did not substantially reduce model fit (ΔAIC < 2, Table 1c). Together, these results indicate that the apparent differences observed in the full dataset (*Model 1*) were driven by unequal body size distributions among nest types, rather than intrinsic effects of nest structure.

## Discussion

Metabolic rate scaled positively with body mass across all models, consistent with well-established allometric relationships in vertebrates (4,18). While initial analyses of the full dataset suggested differences in metabolic scaling among nest types, these effects disappeared when analyses were restricted to species within a shared body mass range. This suggests that unequal body size distributions among nest types may contribute to the apparent differences, although the reduced sample size and narrower body mass range may also limit statistical power.

Nest architecture is widely assumed to influence thermal environments during incubation, with enclosed nests (domes and cavities) reducing convective heat loss and buffering temperature fluctuations (1,2). Under such conditions, selection might be expected to reduce the need for elevated metabolic rates in species using more thermally buffered nests, whereas species nesting in exposed environments may experience higher energetic demands, resulting in higher metabolic rates. However, within the present dataset, these thermal differences do not translate into detectable differences in adult metabolic rate once body size and phylogeny are accounted for.

The strong phylogenetic signal observed across models (λ ≈ 0.91–0.94) further suggests that metabolic rate is heavily structured by shared evolutionary history. This highlights the importance of phylogenetically controlled analyses, as correlations between ecological traits and physiological variables may otherwise reflect underlying phylogenetic structure rather than independent ecological effects.

A major limitation in this study is the heterogeneity of metabolic rate measurements within the available dataset. Although basal and standard metabolic rates may reflect comparable physiological condition in avian studies, differences in terminology and measurement protocols were not systematically assessed. Furthermore, seasonal variation, latitude and climatic conditions were not accounted form despite their known influence on avian metabolism. These factors may obscure or confound relationships between nest architecture and metabolic rate.

Although our dataset was sufficient to detect strong allometric scaling, it only includes 85 species from a clade comprising over 6000 species. Broader taxonomic and environmental sampling is needed to determine whether the absence of a nest-type effect is general across passerines, and additional data may reveal context-dependent relationships between nest structure and metabolic rate that are not detectable at this scale. Nest type is also associated with other ecological characteristics, such as habitat use (19,20) and foraging ecology, which may influence energetic demands indirectly. Incorporating variables such as climate, incubation behaviour, and developmental strategies may help clarify the pathways linking nest architecture and energetics.

Overall, this exploratory analysis found no consistent association nest type and metabolic rate beyond the effects of body size and phylogeny within the present dataset. These findings highlight the importance of accounting for underlying data structure in comparative analyses and provide basis for future investigation incorporating standardized metabolic measurements and environmental covariates.

## Figures

**Figure 1a:**
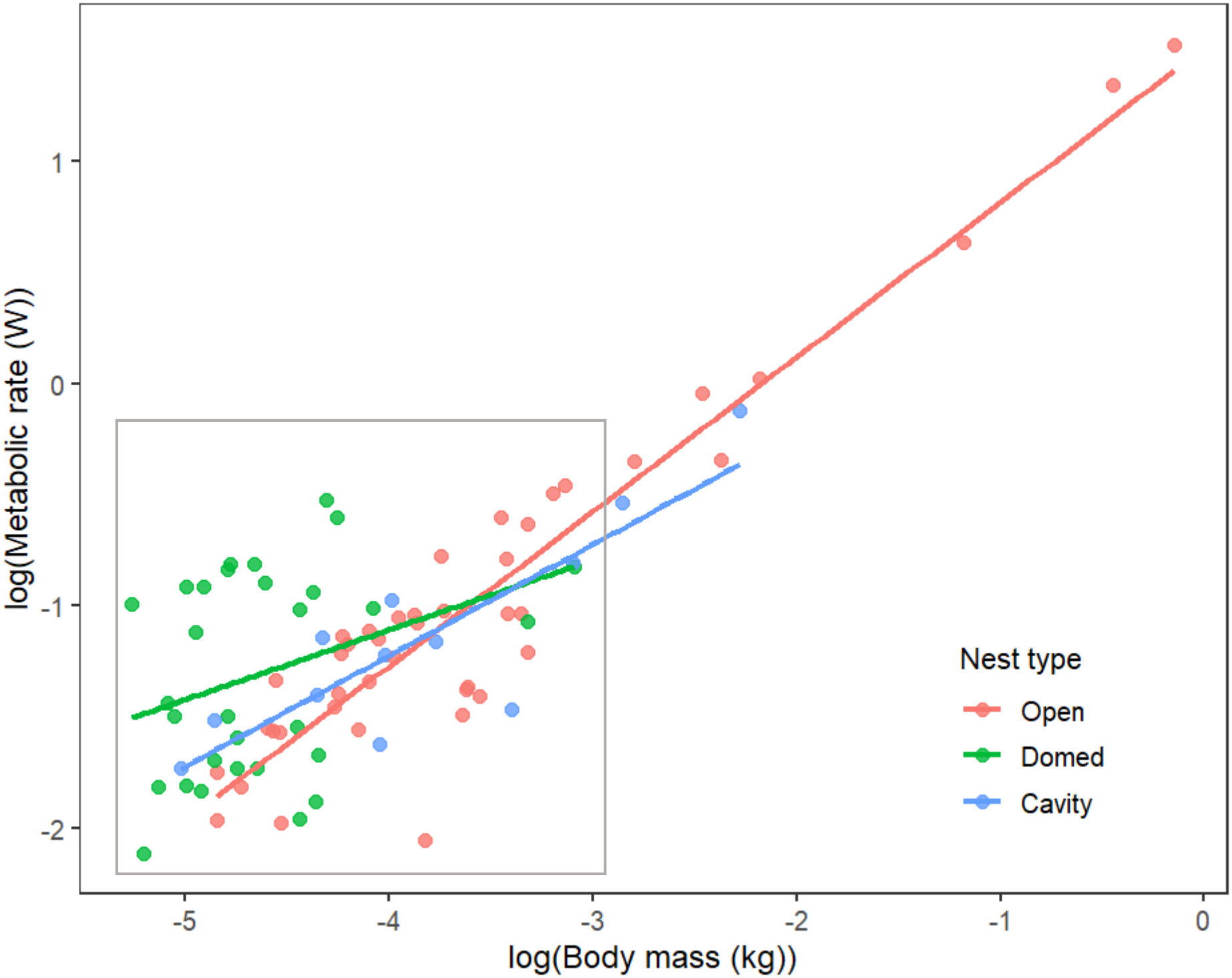
Plot of the logarithm of the metabolic rate (MR), versus the logarithm of body mass for 85 species of songbird. The data were plotted by nest type (open n=43, domes n=30 and cavity n=12). Estimates can be found in Table 1 model 1. The regression lines show a strong positive association between log MR and log body mass. The subset of overlapping masses used for model 2 and 3 are indicated by the box.

**Figure 1b:**
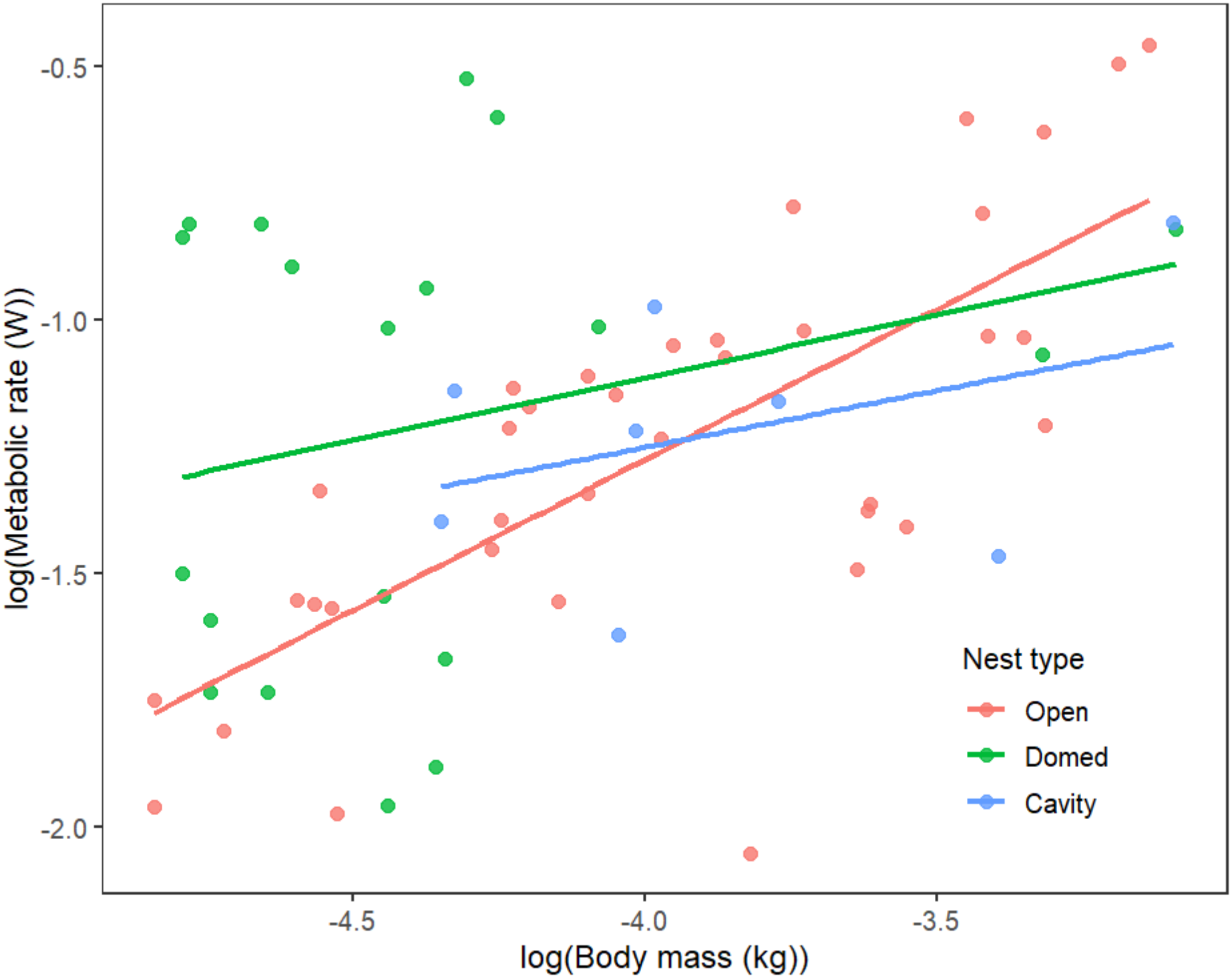
Plot of the logarithm of the metabolic rate (MR), versus the logarithm of body mass for 63 species of songbird. The data were plotted by nest type (open n=36, domes=19 and cavity n=8) using a subset of the full dataset, used for models 2 and 3. We included only datapoints with overlapping masses to exclude the possibility of differences in MR between nest type being driven by body size.

## Specifications

### Authors’ contributions

The study was conceived by KLL, MEH.

Data were processed by KLL.

The analyses were conducted by KLL.

The manuscript was written by KLL with input from MEH.

## Acknowledgments

We would like to thank Jim McClean, Drew Allen and thesis reviewers for helpful feedback on the manuscript. We express our gratitude to research groups compiling fantastic trait databases such as Animals Traits.

## Data Accessibility

Nest data used to generate our results are archived in Dryad https://datadryad.org/dataset/doi:10.5061/dryad.mpg4f4r25. Trait data (including MR & body mass) are available from https://animaltraits.org/. The dataset and code used for our analyses are available from: 10.5281/zenodo.24865304

## Ethics

No animal ethics approval was required to conduct this research as it was based on historic collections.

## Diversity statement

We strongly support diversity in Science (21). The authors represent different career stages (ECR and Professor), originate from different countries (Australia, France and Austria). At least one author identifies as a sexual minority and at least one author identifies as neurodivergent.

